# Hill-type and cross-bridge muscle models fundamentally differ in their response to quick-releases

**DOI:** 10.64898/2026.12.01.770481

**Authors:** Edwin D.H.M. Reuvers, Koen K. Lemaire, Dinant A. Kistemaker

## Abstract

The mechanical behaviour of muscles during rapid shortening is an important aspect of muscle mechanics and is commonly investigated using quick-release experiments. Interpreting such experiments requires distinguishing between shortening of the contractile tissue (contractile element; CE) and that of the series elastic tissue. Quantifying their respective contributions depends on (implicit) modelling assumptions. Here, we examined how Hill-type and cross-bridge models differ in their predictions of CE behaviour during quick-releases. We used a Hill-type and a two-state Huxley-type muscle–tendon complex (MTC) model with matched steady-state concentric CE force–velocity relationships. These models were used to simulate (1) instantaneous quick-releases, to distinguish the instantaneous CE response from subsequent shortening, and (2) 10-ms quick-releases resembling experimental conditions. Responses to instantaneous quick-releases differed fundamentally between models. In the Huxley-type model, an instantaneous decrease in MTC length caused an instantaneous decrease in CE length through elastic deformation of attached cross-bridges. In the Hill-type model, CE velocity changed instantaneously according to the force–velocity relationship, without an instantaneous change in CE length. Subsequent CE shortening velocity was lower in the Huxley-type than in the Hill-type model, reducing the between-model difference between CE length change, although the decrease in CE length remained slightly greater in the Huxley-type model after 10 ms. For 10-ms quick-releases matching experimental conditions, the decrease in CE length was also greater in the Huxley-type model than in the Hill-type model. Our findings demonstrate that Hill-type and cross-bridge muscle models differ in both their instantaneous response to quick-releases and their subsequent CE shortening.

## 1 Introduction

Experiments imposing quick changes in force or length on muscles have long been used to investigate muscle mechanics (e.g. Bahler, 1967; Cavagna, 1970; Ettema and Huijing, 1989; Ford et al., 1977; Hill, 1938; Hof, 1998; Huxley and Simmons, 1971; Jewell and Wilkie, 1958; Wilkie, 1949). Interpreting these experiments requires distinguishing the response of the contractile and elastic components that compromise a muscle–tendon complex (MTC). For example, to estimate series elastic element (SEE) stiffness from quick-release experiments, the imposed MTC length is commonly attributed entirely to SEE length change (e.g. Blümel et al., 2012). However, as acknowledged by Hill (1950), the contractile element (CE) also shortens during a quick-release. This has important consequences, as ignoring CE shortening leads to overestimating SEE shortening and, consequently, underestimating SEE stiffness (Reuvers and Kistemaker, 2025).

In isolated muscle fibres, a rapid shortening step immediately decreases force, followed by a slower change towards steady state (Ford et al., 1977; Huxley and Simmons, 1971). Conversly, a rapid decrease in force immediately decreases fibre length (Piazzesi et al., 2002). Quick-release experiments on whole MTC preparations impose rapid decreases in either MTC length (e.g. Blangé et al., 1972; Ettema and Huijing, 1989; Woittiez et al., 1987) or force (e.g. Allen and Barclay, 2022; Bahler, 1967; Cavagna, 1970; Jewell and Wilkie, 1958; Joyce and Rack, 1969; Wells, 1965), and similarly lead to rapid changes in CE force and length.

The interpretation of quick-releases depends on the assumed mechanical and dynamical behaviour of CE. In cross-bridge models (e.g. Huxley, 1957) and their distribution-moment approximations (e.g. Zahalak, 1981), CE force depends on the distribution of attached cross-bridges over bond lengths, *n* (*x*). This distribution is subject to the dynamics of attachment and detachment and consequently cannot change shape instantaneously. An instantaneous change in CE force therefore involves an instantaneous shift of the cross-bridge distribution, corresponding to an instantaneous change in CE length. Subsequent CE shortening (velocity) then depends on cross-bridge kinetics. This response to a quick-release is fundamentally different from that of Hill-type models. In Hill-type models, CE length change is obtained by integrating CE velocity over time. An instantaneous change in CE force therefore changes CE velocity but cannot produce an instantaneous change in CE length. Subsequent CE shortening (velocity) then depends on the CE force–velocity relationship. Consequently, what can be inferred from quick-release experiments about the instantaneous CE response and subsequent CE shortening depends on the assumptions made about muscle mechanics and dynamics.

The objective of this study was to examine the differences in CE behaviour during quick-releases between Hill-type and cross-bridge models, both qualitatively and quantitatively. For this purpose, we simulated quick-releases using a Hill-type and a two-state Huxley-type MTC model and examined the resulting CE length changes.

## 2 Methods

### 2.1 Muscle–tendon complex models

Both the Hill-type and Huxley-type MTC model comprised a contractile element (CE) arranged in series with a series elastic element (SEE) and in parallel with a parallel elastic element (PEE). The models used identical excitation dynamics and force–length relationships for CE, SEE, and PEE. Muscle parameter values were taken from rat *m. gastrocnemius medialis* set GM1 in Table S1 of Reuvers and Kistemaker (2025). The Hill-type and Huxley-type models are described in full by Reuvers and Kistemaker (2025) and Lemaire et al. (2016), respectively. Below, we describe only the modifications and details relevant to the present study.

In our Huxley-type model, cross-bridge attachment and detachment rate functions were based on Huxley (1957):

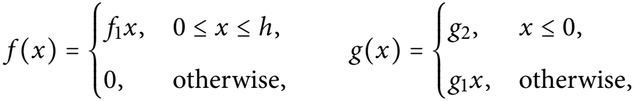

where *x* denotes the distance of an actin attachment site from the equilibrium position of the myosin sliding element and *h* denotes the maximum axial displacement at which a myosin head can attach to an actin binding site. CE force depends on the first order moment of the distribution of attached cross-bridges:

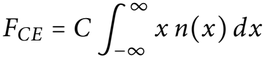

where the constant *C* was chosen such that the isometric steady-state distribution at optimum CE length and maximal active state yielded maximal isometric CE force.

At optimum CE length and maximal active state, we optimised the rate parameters of the Huxley-type model by minimising the root-mean-square difference between its steady-state CE force–velocity relationship and that of the Hill-type model (see below). Following Huxley (1957), we fixed the ratio *g*_1_ /*f*_1_ at 0.23 and estimated *f*_1_ and *g*_2_. This yielded *f*_1_ = 806 s^−1^, *g*_1_ = 185 s^−1^, and *g*_2_ = 3819 s^−1^.

The CE force–velocity relationship of our Hill-type model followed Hill (1938): *v*_*CE*_ *= b*(*F*_*CE*_ *F*_*isom*_)*F*_*CE*_ *+ a*, where *F*_*isom*_ is the CE length-dependent maximal isometric force. Consequently, CE shortening velocity at a given relative force (*F*_*CE*_ /*F*_*isom*_) depends on CE length, whereas it is independent of CE length in the present Huxley-type formulation. For an unbiased comparison, we made the normalised Hill-type CE force–velocity relationship independent of CE length, by scaling *a* with the ratio of maximal isometric force at the current CE length to that at optimum CE length.

### 2.2 Quick-release simulations

We simulated quick-releases at ten initial MTC lengths spaced 1 mm (~7.6% of optimum CE length) apart, from an MTC length yielding very low isometric force to at most 3 mm beyond the MTC length yielding maximal isometric force, following Reuvers and Kistemaker (2025). Each quick-release started with maximal stimulation at constant MTC length until steady state was reached, after which MTC length was decreased by 0.2 mm (200 µm). Both models had identical MTC length and stimulation over time as inputs.

First, we imposed instantaneous quick-releases (i.e. an instantaneous decrease in MTC length). We calculated both the instantaneous CE length change and the total CE length change 10 ms after release onset. Second, to more closely resemble quick-release experiments *in situ* (which take approximately 10 ms using the commonly used Aurora Scientific 300C series motor; see Reuvers et al. (2026)), we imposed quick-releases lasting 10 ms, during which MTC length decreased at constant velocity. We calculated the change in CE length at the end of this 10-ms release.

### 2.3 CE length change in response to an instantaneous quick-release

For the instantaneous quick-releases, we analytically calculated CE length change from the cross-bridge displacement required to maintain force equilibrium between CE, PEE and SEE (see Figure 2). Figure 2A shows the steady-state distribution for *v*_*CE*_ *=* 0: *n*_*SS*_ *= f*_1_/ (*f*_1_ + *g*_1_). From Figure 2B it can be readily observed that CE force before the quick-release is proportional to:

**Figure 1:**
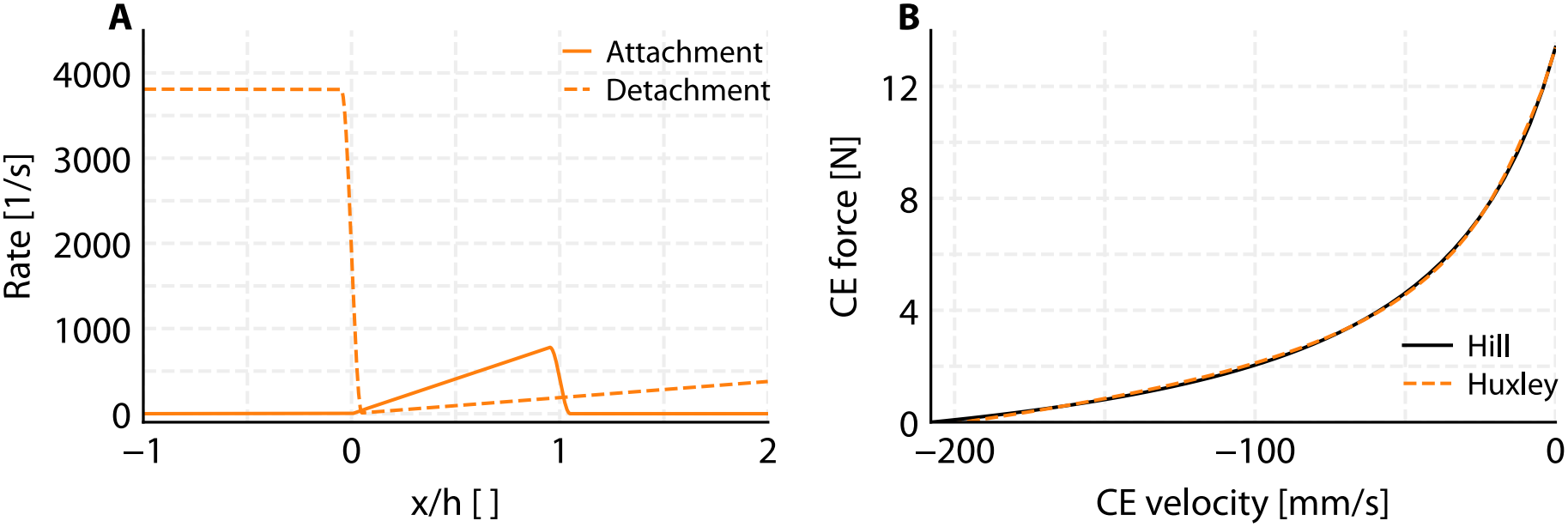
Rate functions of the Huxley-type model and resulting steady-state CE force–velocity relationship and Hill-type CE force–velocity relationship. The rate constants of the Huxley-type model were fitted to minimise the root-mean-square difference between the resulting steady-state CE force–velocity relationship and that of the Hill-type model. (A) Cross-bridge attachment rate (*f* (*x*), solid line) and detachment rate (*g* (*x*), dashed line), as functions of bond length *x*. (B) Comparison of the steady-state CE force–velocity relationships of the Huxley-type model (orange dashed line) and the Hill-type model (black solid line).

**Figure 2:**
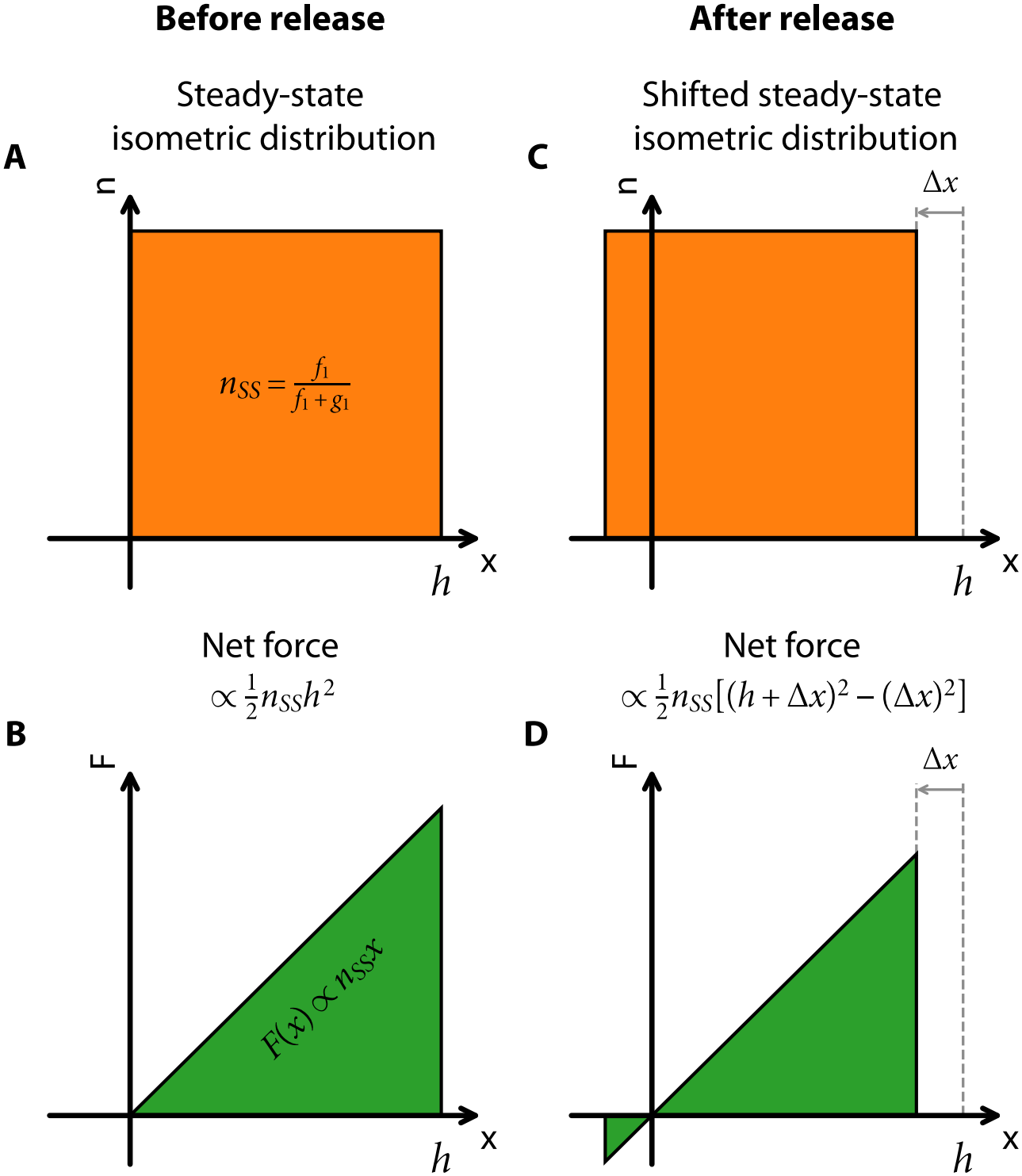
Schematic representation of the cross-bridge distribution and cross-bridge force immediately before and after an instantaneous quick-release. A) Steady-state cross-bridge distribution at maximal isometric CE force, with attached cross-bridges distributed over the range 0 ≤ *x* ≤ *h*. B) The force exerted by an attached cross-bridge increases linearly with its displacement *x*; the total CE force is proportional to the area under the curve. C) Due to the quick-release, the cross-bridge distribution shifts instantaneously by Δ*x*. D) This results in a decrease in total CE force, which corresponds to the signed area under the curve.

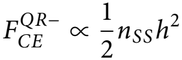

During an instantaneous quick-release, cross-bridge attachment and detachment cannot occur because these processes have finite rates. Therefore, the distribution retains its shape but shifts by Δ*x* (Figure 2C) to maintain force equilibrium. Adding the positive (*x >* 0) and negative (*x <* 0) force contributions from attached cross-bridges (see Figure 2D) gives:

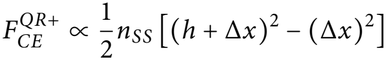

Cross-bridge displacement Δ*x* is related to CE length change (Δ*L*_*CE*_) by:

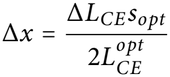

where 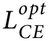 and *s*_*opt*_ are optimum CE and sarcomere lengths, respectively.

For the prescribed MTC length change, we used Newton’s method to find Δ*L*_*CE*_ such that the sum of CE and PEE forces equalled SEE force after the quick-release: 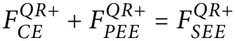.

## 3 Results

For instantaneous quick-releases of 200 µm, CE length decreased instantaneously by 12.6 ± 2.4 µm in the Huxley-type model (see Table 1). Its variation across initial MTC lengths reflects the relative stiffness of CE and SEE (see Supplementary Material). For a given initial CE length, the instantaneous decrease in CE length relative to the imposed MTC shortening was approximately constant across release amplitudes (see Supplementary Material). As explained before, CE length did not change instantaneously in the Hill-type model (but resulted in an instantaneous change in CE velocity). Subsequent CE shortening velocity was lower in the Huxley-type model than in the Hill-type model, reducing the between-model difference in CE length change (Figure 3). Nevertheless, 10 ms after the release, the decrease in CE length remained greater in the Huxley-type model than in the Hill-type model (84.6 ± 7.7 vs. 78.7 ± 9.2 µm; Table 1). For the Hill-type and Huxley-type model, the decrease in CE length represented 39.3% and 42.3% of the imposed decrease in MTC length, respectively.

**Table 1.** Predicted decrease in CE length for various quick-releases. Initial CE lengths refer to CE length before release and are similar for both protocols. A decrease in CE length is reported as a positive magnitude. For reference, optimum CE length was 13.2 mm.

|  | **Model** | **QR01** | **QR02** | **QR03** | **QR04** | **QR05** | **QR06** | **QR07** | **QR08** | **QR09** | **QR10** |
|---|---|---|---|---|---|---|---|---|---|---|---|
| *Initial CE length* |  |  |  |  |  |  |  |  |  |  |  |
| CE length [mm] |  | 16.0 | 15.0 | 13.9 | 12.9 | 12.0 | 11.0 | 10.1 | 9.3 | 8.5 | 7.7 |
| *Instantaneous quick-release* |  |  |  |  |  |  |  |  |  |  |  |
| Instantaneous decrease in CE length [*µ*m] | Hill | 0.0 | 0.0 | 0.0 | 0.0 | 0.0 | 0.0 | 0.0 | 0.0 | 0.0 | 0.0 |
| Instantaneous decrease in CE length [*µ*m] | Huxley | 12.3 | 11.3 | 10.9 | 10.8 | 11.0 | 11.4 | 12.1 | 13.3 | 15.0 | 18.2 |
| Total decrease in CE length over 10 ms [*µ*m] | Hill | 80.9 | 74.2 | 71.6 | 70.7 | 71.2 | 73.0 | 76.3 | 81.4 | 88.8 | 99.0 |
| Total decrease in CE length over 10 ms [*µ*m] | Huxley | 87.4 | 81.3 | 78.8 | 77.8 | 78.0 | 79.5 | 82.4 | 86.8 | 93.1 | 101.2 |
| *10-ms quick-release* |  |  |  |  |  |  |  |  |  |  |  |
| Total decrease in CE length over 10 ms [*µ*m] | Hill | 42.5 | 38.8 | 37.3 | 37.0 | 37.4 | 38.6 | 40.7 | 44.0 | 49.1 | 57.5 |
| Total decrease in CE length over 10 ms [*µ*m] | Huxley | 50.8 | 46.8 | 45.3 | 44.8 | 45.2 | 46.4 | 48.7 | 52.3 | 57.9 | 66.7 |

**Figure 3:**
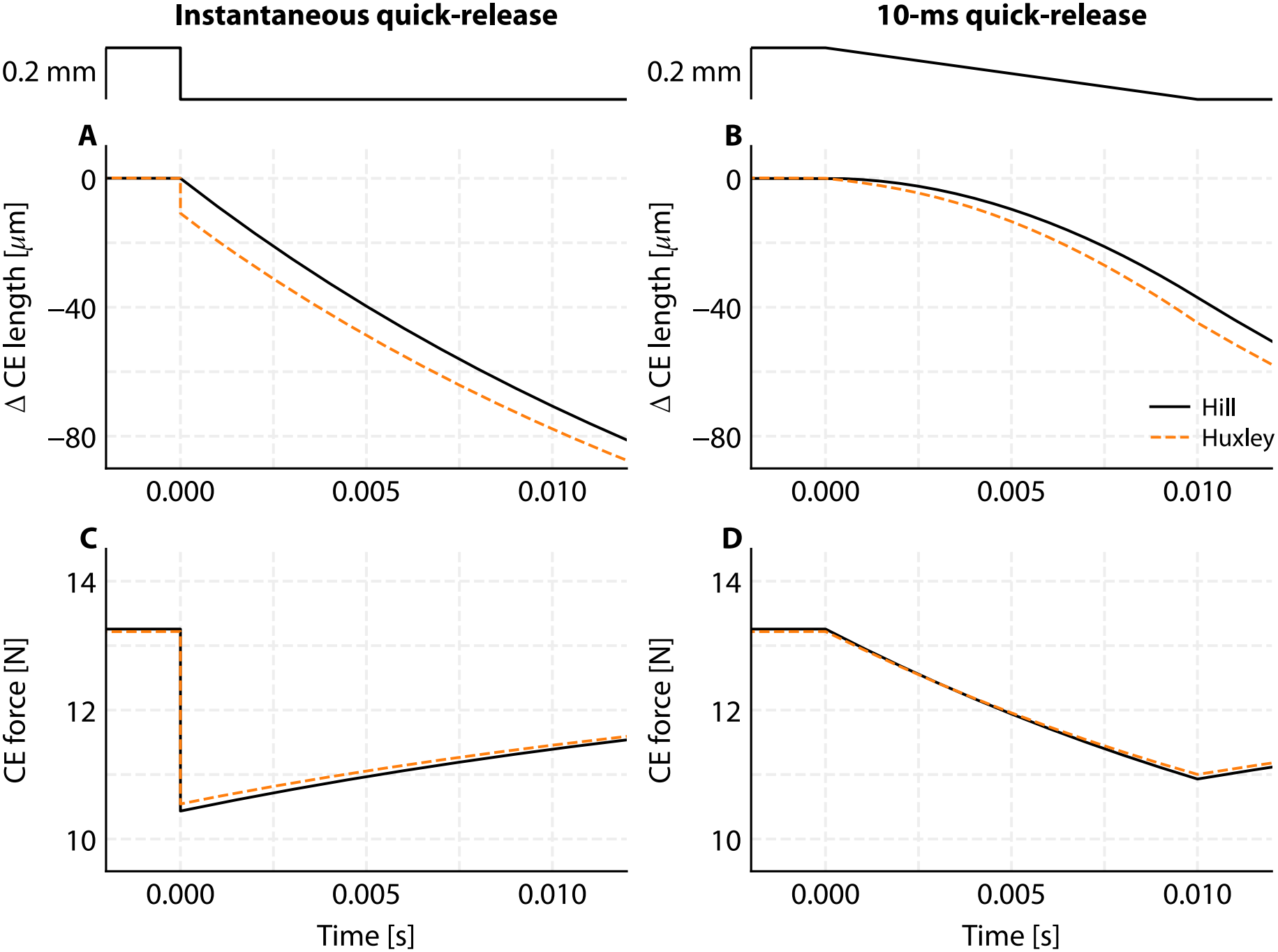
CE length changes and CE force in response to instantaneous and 10-ms duration quick-releases. The imposed 200-µm MTC shortening is shown at the top. A, B) CE length changes relative to CE length immediately before release onset (12.9 mm; 98% optimum CE length). C, D) CE force. Predictions of the Hill-type and Huxley-type MTC models are shown by the solid black and dashed orange lines, respectively.

For quick-releases of 200 µm with a duration of 10 ms, the decrease in CE length was also greater in the Huxley-type model than in the Hill-type model across all initial MTC lengths (50.5 ± 7.0 vs. 42.3 ± 6.6 µm; Table 1). For the Hill-type and Huxley-type model, the decrease in CE length represented 25.2% and 21.1% of the imposed decrease in MTC length, respectively.

Both models predicted a smaller decrease in CE length during 10-ms quick-releases than during the first 10 ms following an instantaneous quick-release. During 10-ms quick-releases, CE force decreased gradually, whereas CE force decreased instantaneously for instantaneous quick-releases, resulting in higher CE shortening velocities early in the response.

## 4 Discussion

In this study, we showed that Hill-type and cross-bridge muscle models differ fundamentally in their response to quick-releases, even when the steady-state concentric CE force–velocity relationships are closely matched. An instantaneous quick-release results in an instantaneous decrease in CE length in a cross-bridge model, but not in a Hill-type model. Our simulations quantified the instantaneous decrease in CE length and the subsequent decrease in CE length over the following 10 ms, showing that the greater instantaneous decrease in the cross-bridge model was partly offset by greater subsequent CE shortening in the Hill-type model (Figure 3).

The instantaneous decrease in CE length predicted by our cross-bridge model reflects the elasticity of attached cross-bridges. This response is consistent with the immediate decrease in force following rapid muscle fibre shortening (Ford et al., 1977; Huxley and Simmons, 1971) and the immediate decrease in muscle fibre length following a rapid force decrease (Piazzesi et al., 2002). Subsequent transient responses have partly been attributed to structural changes in attached cross-bridges (Huxley and Simmons, 1971; Piazzesi and Lombardi, 1995; Piazzesi et al., 2002), which our two-state model does not represent. However, our aim was to illustrate the fundamental difference in the CE behaviour during quick-releases between cross-bridge and Hill-type models. In this regard, it should be noted that the instantaneous CE length change in response to an instantaneous change in CE force is a general feature of any cross-bridge model in which force arises from a distribution of elastic, attached cross-bridges whose state transitions occur at finite rates. This contrasts with Hill-type models, in which CE length change is obtained by integrating CE velocity over time and therefore cannot occur instantaneously. The difference between cross-bridge and Hill-type models also affects the response in the opposite direction, where cross-bridge elasticity contributes to short-range stiffness during stretch (e.g. Campbell and Moss, 2000; Campbell and Moss, 2002; Hill, 1968; Rack and Westbury, 1974). It is therefore no surprise that predictions derived from conventional Hill-type models differ from the experimentally measured initial force response to stretch (van der Zee et al., 2026). Thus, cross-bridge elasticity provides a common explanation for the immediate CE responses to both rapid shortening and rapid stretch that are not captured by Hill-type formulations. We note that during slower length changes, such as the stretch–shortening cycles occurring during everyday locomotion, these transient responses play a minor role, and differences between Hill-type and Huxley-type models are small (Lemaire et al., 2016).

Note that, to ensure an unbiased comparison between the models, we scaled the Hill parameter *a* both above and below optimum CE length, such that (maximum) shortening velocity was not affected by CE length. This scaling is commonly applied above optimum CE length based on experimental findings (e.g. Gordon et al., 1966), but not below optimum CE length, where shortening velocity decreases with decreasing length (Bahler et al., 1968; Matsumoto, 1967). To our knowledge, this CE length dependence of CE shortening velocity (below optimum CE length) is generally not incorporated in cross-bridge models. This warrants further investigation, especially in light of recent developments in cross-bridge modelling (e.g. van der Zee et al., 2026).

Our findings distinguish two aspects of quick-release experiments: the instantaneous CE response and subsequent CE shortening over a finite time interval. In our simulations, subsequent CE shortening over 10 ms substantially exceeded the instantaneous decrease in CE length. The implications of the differences between Hill-type and cross-bridge models in their responses to quick-releases therefore depend on which aspect of the quick-release is investigated.

## Acknowledgements

We thank the anonymous reviewers of Reuvers and Kistemaker (2025) for their feedback, which contributed to the motivation for this study.

## Data and resource availability

All data, code, and materials used in this study are openly available:

- **GitHub repository:** All raw data, processed data, and analysis code are hosted on GitHub at https://github.com/edwinreuvers/qr-hill-vs-cb.
- **Reproducible analysis website:** Full analysis pipeline — including data, analysis code, and figure/table generation — is available at https://edwinreuvers.github.io/publications/qr-hill-vs-cb.

## Supplementary material

In this supplementary material, we explain how an instantaneous decrease in MTC length results in an instantaneous decrease in CE length in the Huxley-type MTC model, and why the magnitude of this CE length change depends on initial CE length. We first contrast the instantaneous responses of the Hill-type and Huxley models, and then show how the relative stiffness of CE and SEE determines how the imposed MTC shortening is distributed between them.

In a Hill-type MTC model, an instantaneous change in CE force changes CE velocity but does not result in an instantaneous change in CE length. Consequently, the instantaneous (or high-frequency) stiffness CE is infinite, and the imposed MTC length step is therefore entirely taken up by SEE. As explained in Kistemaker and Rozendaal (2011) the instantaneous stiffness of the MTC equals that of SEE.

In a Huxley-type MTC model, attached cross-bridges deform elastically during the instantaneous step, allowing CE length to change immediately. Both CE and SEE therefore accommodate part of the imposed MTC shortening. The instantaneous CE stiffness describes the elastic response of the existing attached cross-bridge population. It differs from the slope of the isometric CE force–length relationship, which compares equilibrium states with different attached cross-bridge populations. Here, we consider only instantaneous stiffness: the force change per unit length change during an instantaneous step before any cross-bridge attachment or detachment can occur.

### Instantaneous length changes in the Huxley-type MTC model

The remainder of this supplementary material concerns the Huxley-type MTC model. Writing the pre-release distribution as *n*^−^(*x*), CE force before the release 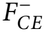 is:

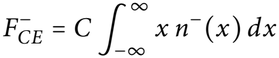

where *C* is a constant, chosen such that the isometric steady-state distribution at optimum CE length and maximal active state yields maximal isometric CE force. During an instantaneous quick-release, cross-bridge attachment and detachment cannot occur. The existing distribution therefore shifts without changing its shape. A cross-bridge displacement Δ*x* yields CE force after the release 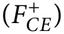 of:

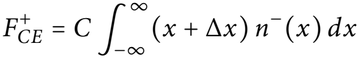

The resulting change in CE force is therefore:

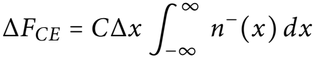

Here, changes are defined as post-release minus pre-release values, so decreases in CE length and force yield negative values. Because cross-bridge displacement is proportional to CE length change, the instantaneous CE stiffness is:

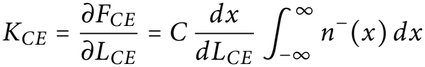

Note that this derivative describes an instantaneous change in CE length while the attached cross-bridge populations remain fixed. We therefore do not need to take into account the stiffness due to the isometric CE force–length 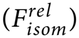 relationship (see also Kistemaker and Rozendaal (2011)). In our model, this relationship affects cross-bridge attachment through:

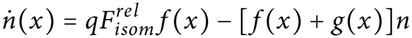

where 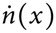 describes the change in fraction of attached cross-bridge at position *x*. At a fixed CE length, the steady-state distribution is:

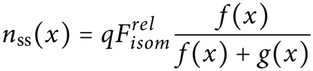

Thus, the CE isometric force–length relationship determines the maximal fraction of attached cross-bridges. During the instantaneous quick-release, each attached cross-bridge changes position from *x* to *x +* Δ*x*, but remains attached. The distribution therefore shifts according to *n*^*+*^ (*x +* Δ*x*) *= n*^−^ (*x*): its shape, height, and area remain unchanged. A change in *F*_*isom,rel*_ affects subsequent attachment, but does not rescale the distribution during the step. Consequently:

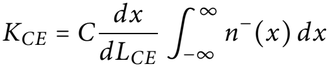

Instantaneous CE stiffness of a Huxley-type model is therefore proportional to the area under the attached cross-bridge distribution. In our model, the isometric CE force–length relationship changes the fraction of attached cross-bridges, but not its shape. Consequently, instantaneous CE stiffness is proportional to pre-release CE force: 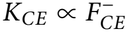.

SEE force typically increases non-linearly with SEE length above slack length. In this study we modelled a quadratic SEE force–length relationship:

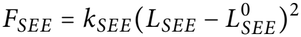

Thus, SEE stiffness is:

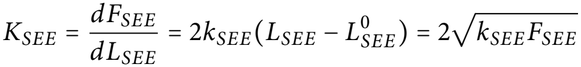

With negligible PEE force, CE force change equals SEE force change. Their length changes must also add up to the imposed MTC length change. For a small instantaneous decrease in MTC length, this gives:

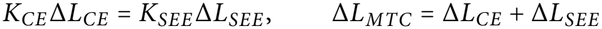

Consequently:

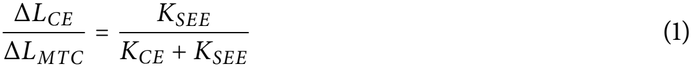

At shorter CE lengths on the ascending limb of the CE force–length relationship, fewer cross-bridges are attached before the quick-release, reducing instantaneous CE stiffness. This may seem counterintuitive because the isometric CE force–length curve is steeper at these lengths. However, as described above, instantaneous CE stiffness is proportional to ∫*n*^−^(*x*) *dx*, while no cross-bridges can attach or detach during the quick-release. As a result, the slope of the CE isometric force–length relationship does not contribute to instantaneous CE stiffness. Because 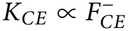, whereas 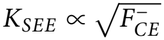 when PEE force is negligible, CE becomes more compliant relative to SEE at shorter initial CE lengths and accommodates more of the imposed shortening.

For each instantaneous quick-release, we calculated the instantaneous stiffness of CE and SEE by dividing the force decrease in each element by its shortening:

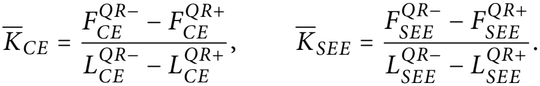

These stiffness values describe the force decrease per unit shortening during the release. For reference, optimum CE length was 13.2 mm.

**Table S1:** Instantaneous CE stiffness, effective SEE stiffness and instantaneous decrease in CE length for 200-µm quick-releases at different initial CE lengths. Optimum CE length was 13.2 mm. A decrease in CE length is reported as a positive magnitude.

| **Pre-release CE length [mm]** | **Effective CE stiffness [N/mm]** | **Effective SEE stiffness [N/mm]** | **Instantaneous decrease in CE length [*µ*m]** |
|---|---|---|---|
| 12.9 | 246.7 | 14.1 | 10.8 |
| 10.1 | 191.5 | 12.4 | 12.1 |
| 7.7 | 74.3 | 7.5 | 18.2 |

Near optimum CE length, CE was approximately 17 times stiffer than SEE. At 59% of optimum CE length, it was only 10 times stiffer. CE therefore took up more of the same 200 µm MTC shortening: 18.2 µm at the shorter CE length, compared with 10.8 µm near optimum CE length.

The relative stiffness of CE and SEE thus determines how the imposed MTC shortening is divided between CE and SEE (Equation 1). For small instantaneous releases from the same initial CE length, a larger imposed MTC shortening produces more shortening of both elements, while their relative contributions remain approximately constant (see table below).

**Table S2:** Instantaneous decrease in CE length for different imposed decreases in MTC length from the same initial state (CE length: 12.9 mm ≈ 98% 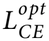; CE force: 13.2 N). A decrease in CE length is reported as a positive magnitude.

| **Imposed MTC shortening [µm]** | **Instantaneous decrease in CE length [µm]** | **CE shortening / MTC shortening [%]** | **CE force after release [N]** |
|---|---|---|---|
| 100.0 | 5.6 | 5.6 | 11.8 |
| 200.0 | 10.8 | 5.4 | 10.5 |
| 400.0 | 20.5 | 5.1 | 8.2 |

## References

Allen, P. D. and Barclay, J. K. (2022). The Mechanical Properties of in Situ Canine Skeletal Muscle. Frontiers in Physiology Volume 13 - 2022,.

Bahler, A. (1967). Series elastic component of mammalian skeletal muscle. American Journal of Physiology-Legacy Content 213, 1560–1564.

Bahler, A. S., Fales, J. T. and Zierler, K. L. (1968). The Dynamic Properties of Mammalian Skeletal Muscle. Journal of General Physiology 51, 369–384.

Blangé, T., Karemaker, J. M. and Kramer, A. E. J. L. (1972). Elasticity as an expression of cross-bridge activity in rat muscle. Pflügers Archiv 336, 277–288.

Blümel, M., Hooper, S. L., Guschlbauerc, C., White, W. E. and Büschges, A. (2012). Determining all parameters necessary to build Hill-type muscle models from experiments on single muscles. Biological Cybernetics 106, 543–558.

Campbell, K. S. and Moss, R. L. (2000). A thixotropic effect in contracting rabbit psoas muscle: Prior movement reduces the initial tension response to stretch. The Journal of Physiology 525, 531–548.

Campbell, K. S. and Moss, R. L. (2002). History-Dependent Mechanical Properties of Permeabilized Rat Soleus Muscle Fibers. Biophysical Journal 82, 929–943.

Cavagna, G. A. (1970). The series elastic component of frog gastrocnemius. The Journal of Physiology 206, 257–262.

Ettema, G. J. C. and Huijing, P. A. (1989). Properties of the tendinous structures and series elastic component of EDL muscle-tendon complex of the rat. Journal of Biomechanics 22, 1209–1215.

Ford, L. E., Huxley, A. F. and Simmons, R. M. (1977). Tension responses to sudden length change in stimulated frog muscle fibres near slack length. The Journal of Physiology 269, 441–515.

Gordon, A. M., Huxley, A. F. and Julian, F. J. (1966). The variation in isometric tension with sarcomere length in vertebrate muscle fibres. The Journal of Physiology 184, 170–192.

Hill, A. V. (1938). The heat of shortening and the dynamic constants of muscle. Proceedings of the Royal Society of London. B. Biological Sciences 126, 136–195.

Hill, A. V. (1950). The series elastic componet of muscle. Proceedings of the Royal Society of London. B. Biological Sciences 137, 273–280.

Hill, D. K. (1968). Tension due to interaction between the sliding filaments in resting striated muscle. The effect of stimulation. The Journal of Physiology 199, 637–684.

Hof, A. L. (1998). In vivo measurement of the series elasticity release curve of human triceps surae muscle. Journal of Biomechanics 31, 793–800.

Huxley, A. F. (1957). Muscle Structure and Theories of Contraction. Progress in Biophysics and Biophysical Chemistry 7, 255–318.

Huxley, A. F. and Simmons, R. M. (1971). Proposed Mechanism of Force Generation in Striated Muscle. Nature 233, 533–538.

Jewell, B. R. and Wilkie, D. R. (1958). An analysis of the mechanical components in frog’s striated muscle. The Journal of Physiology 143, 515–540.

Joyce, G. C. and Rack, P. M. H. (1969). Isotonic lengthening and shortening movements of cat soleus muscle. The Journal of Physiology 204, 475–491.

Kistemaker, D. A. and Rozendaal, L. A. (2011). In Vivo Dynamics of the Musculoskeletal System Cannot Be Adequately Described Using a Stiffness-Damping-Inertia Model. PLOS ONE 6, e19568.

Lemaire, K. K., Baan, G. C., Jaspers, R. T. and van Soest, A. J. (2016). Comparison of the validity of Hill and Huxley muscle–tendon complex models using experimental data obtained from rat m. Soleus in situ. Journal of Experimental Biology 219, 2228–2228.

Matsumoto, Y. (1967). Validity of the Force-Velocity Relation for Muscle Contraction in the Length Region,$l \leq l_0$. Journal of General Physiology 50, 1125–1137.

Piazzesi, G. and Lombardi, V. (1995). A cross-bridge model that is able to explain mechanical and energetic properties of shortening muscle. Biophysical Journal 68, 1966–1979.

Piazzesi, G., Lucii, L. and Lombardi, V. (2002). The size and the speed of the working stroke of muscle myosin and its dependence on the force. The Journal of Physiology 545, 145–151.

Rack, P. M. H. and Westbury, D. R. (1974). The short range stiffness of active mammalian muscle and its effect on mechanical properties. The Journal of Physiology 240, 331–350.

Reuvers, E. D. H. M. and Kistemaker, D. A. (2025). Accuracy of experimentally estimated muscle properties: Evaluation and improvement using a newly developed toolbox.

Reuvers, E. D. H. M., Maas, H., Noort, W., Bobbert, M. F. and Kistemaker, D. A. (2026). Mechanical power output during stretch–shortening cycles of rat medial gastrocnemius muscle: Influence of various muscle length trajectories. PLOS Computational Biology 22, e1014587.

van der Zee, T. J., Simha, S. N., Milburn, G. N., Campbell, K. S., Ting, L. H. and De Groote, F. (2026). Cross-bridge model for predicting muscle short-range stiffness during movement. PLOS Computational Biology 22, e1014748.

Wells, J. B. (1965). Comparison of mechanical properties between slow and fast mammalian muscles. The Journal of Physiology 178, 252–269.

Wilkie, D. R. (1949). The relation between force and velocity in human muscle. The Journal of Physiology 110, 249–280.

Woittiez, R. D., Brand, C., de Haan, A., Hollander, A. P., Huijing, P. A., van der Tak, R. and Rijnsburger, W. H. (1987). A multipurpose muscle ergometer. Journal of Biomechanics 20, 215–218.

Zahalak, G. I. (1981). A distribution-moment approximation for kinetic theories of muscular contraction. Mathematical Biosciences 55, 89–114.

